# Human embryonic and trophoblast stem cells possess distinct DNA replication stress responses

**DOI:** 10.64898/2026.12.22.776169

**Authors:** Mumingjiang Munisha, Jingyi Gao, Rui Huang, Jordan Khan, John C. Schimenti

## Abstract

Trophoblasts constitute the first lineage specified in developing embryos of placental mammals and are essential for fetal development and maternal health during pregnancy. Genomic instability (GIN) has emerged as a distinctive physiological feature of trophoblasts, yet its underlying molecular mechanisms and the functional consequences of excessive GIN remain unclear. Here, we show that human embryonic and trophoblast progenitors exhibit distinct DNA replication dynamics and responses to replication stress (RS). Human trophoblast stem cells (TSCs) license fewer replication origins and exhibit faster replication fork progression than induced pluripotent stem cells (iPSCs). TSCs also have a limited capacity to resume DNA synthesis following replication fork stalling. Inhibition of DNA replication induced greater accumulation of DNA double-strand breaks and a more pronounced DNA damage response in TSCs than in iPSCs and promoted an STB-like transcriptional program in TSCs. These findings suggest that lineage-specific DNA replication dynamics and stress responses influence genome maintenance and cell fate, with TSCs favoring differentiation under persistent RS.

## Introduction

The mammalian placenta is a transient organ consisting of trophoblast cell types whose biological features resemble cancer cells, including being highly proliferative, invasive, polyploid and having increased copy number variation and mutation rates ^1–3^. Cytotrophoblasts (CTs) are the mononuclear stem cells that proliferate extensively before finally differentiating into extravillous trophoblasts (EVT) and syncytiotrophoblasts (STB) that comprise the villous tree of the mature human placenta. CTs can be derived from blastocysts or first trimester placental tissues, maintained *in vitro*, and give rise to human trophoblast stem cells (TSCs) ^4^. EVTs contain tetraploid genomes ^5^ and invade deep into the endometrium to remodel uterine spiral arteries to channel maternal blood supply to the fetus, whereas STBs undergo cell fusion to form multinucleated cells at the maternal:fetal interface ^6,7^. Recent studies of term placentae showed that placental cells have a high mutation rate resembling some childhood cancer cell types ^2^. These observations suggest that elevated genomic instability (GIN), a chromosomal state characterized by elevated mutations and aneuploidies ^8^, is a property of placental cells. However, we and others have shown that persistent DNA damage and chronic DNA replication stress (one of the most common causes of GIN that is characterized by frequent replication fork stalling and collapse) can have detrimental impacts on placental development and function leading to poor fetal growth in mice ^9–11^. Therefore, to what degree GIN is tolerated in placental cells is still an unresolved question.

While GIN can be caused by many factors, such as deficiencies in DNA repair, DNA damage responses, and chromosome segregation machinery, DNA replication defects constitute the major cause of GIN ^8,12–14^. In eukaryotes, DNA replication initiates from genomic sites known as replication origins. During the G1 phase of the cell cycle, the origin recognition complex (ORC1-6) binds origins and recruits licensing factors, including CDC6 and DNA replication factor 1 (CDT1), which together recruit the Minichromosome maintenance protein 2-7 (MCM2-7) complex onto chromatin. MCM2-7 constitutes the core catalytic subunit of the DNA replicative helicase which unwinds DNA during nascent DNA synthesis. Origins bound by MCM2-7 are considered as licensed and are competent for activation during S-phase. Normally, only a subset of all licensed origins is activated for genome replication, with the excess serving as backups, or “dormant” origins (DOs). DOs play an essential role in protecting cells against DNA replication stress ^15,16^. If replication forks stall due to endogenous or exogenous agents that prohibit DNA synthesis, cells can activate intra-S checkpoint to stabilize and restart stalled forks or activate neighboring DOs to complete DNA replication before the next mitotic entry ^17,18^. If left unresolved, under-replicated regions ultimately contribute to abnormal mitotic chromosomes, such as anaphase bridges or micronuclei, resulting in chromosomal instability ^19^.

Genome maintenance is particularly important in stem cells because they provide the initial pool of progenitors for the developing organ. Deficiencies in MCM2-7, which reduces DOs, have been shown to disrupt stem cell maintenance in various embryonic lineages, such as mouse trophoblast and hematopoietic stem cells, and ultimately contributing to fetal failure ^20–22^. Although mouse TSCs with reduced MCMs were difficult to maintain, mouse embryonic stem cells (mESCs) that harbor the same mutations were easily derived and maintained ^22,23^. This contrast suggests some fundamental mechanistic differences in DNA replication and DNA damage responses between stem cells seeding the first two lineages in the developing blastocyst.

To investigate such potential differences, particularly in human embryonic and extraembryonic progenitors, and to gain mechanistic understanding of how GIN affects trophoblast function, we studied DNA replication dynamics and RS responses in TSCs and human pluripotent stem cells (PSCs, which include iPSCs). We found that TSCs and PSCs possess distinct DNA replication origin licensing activity and DNA replication dynamics. Under replication stress, TSCs activate the DNA damage checkpoint, resulting in the differentiation of TSCs into syncytiotrophoblasts (STB). These findings have important implications in our understanding of the fundamental genome maintenance mechanisms governing early placental development.

## Results

### TSCs license fewer DNA replication origins and exhibit distinct DNA replication dynamics compared to PSCs

ESCs license high levels of DNA replication origins during their short G1 phase, thus helping avoid RS and GIN ^23–25^. Given the differences we observed in the sensitivity of mouse TSCs and ESCs to MCMs deficiency ^22^, we reasoned that these two progenitors may have intrinsic differences in origin licensing capacity and DNA replication dynamics. Analysis of previously published transcriptomic data ^26^ revealed that the expression levels of core DNA replication and licensing factors, including *MCM2-7*, declined during the differentiation of human naive PSCs to TSCs (Fig. 1A). Consistent with the changes in transcripts, MCM2-7 proteins were generally lower in both female and male TSC lines (CT27 and CT29, respectively ^4^) compared to iPSCs (KOLF2.1/J ^27^) in either or both soluble or chromatin-bound fractions (Fig. 1B, C).

**Fig. 1.**
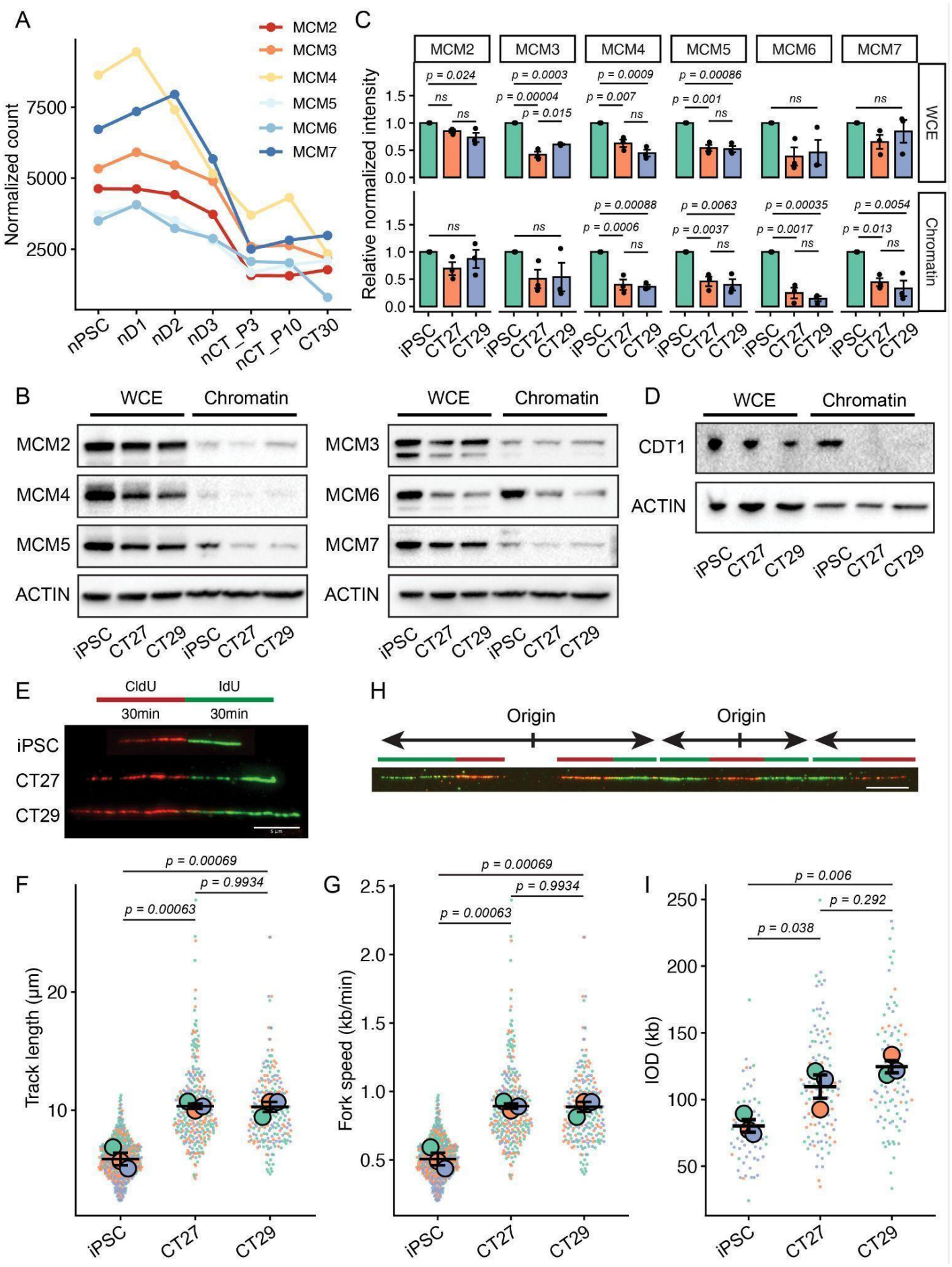
Human TSCs and iPSCs have distinct DNA replication dynamics. (A) Line plot showing changes in MCM2–7 transcript levels during the differentiation of naive pluripotent stem cells (nPSCs), from days 1–3 (nD1–D3) to cytotrophoblasts at passages 3 (nCT_p3) and 10 (nCT_p10). (B) Western blot analysis of MCM2–7 proteins in whole-cell extracts and chromatin fractions of TSCs and iPSCs. (C) Relative quantification of MCM2–7 protein levels. Each dot represents a technical replicate. (D) Western blot analysis of CDT1 in whole-cell extracts and chromatin fractions of TSCs and iPSCs. (E) Thymidine analog pulse-labeling scheme (top) and representative images of DNA fibers from TSCs and iPSCs (bottom). Scale bar, 5 µm. (F, G) Quantification of DNA fiber tract lengths (F) and replication fork speeds (G) in TSCs and iPSCs. (H) Representative image of a combed DNA fiber illustrating the inter-origin distance (IOD), defined as the distance between two adjacent replication origins. Arrows indicate the direction of DNA synthesis. (I) Quantification of IODs in TSCs and iPSCs. In the superplots in (F), (G), and (I), individual fiber measurements are overlaid with circles indicating the mean of each technical replicate; colors distinguish technical replicates. Statistics for (C) and (F-I) were performed using one-way ANOVA followed by Tukey’s multiple comparison test. Error bars indicate SEM.

Chromatin-bound MCM2 and MCM3 were not significantly lower in TSCs, possibly reflecting their distinct nuclear import or export properties that allows them to shuttle in and out of the nucleus based on cell cycle stage ^28^. Remarkably, chromatin-bound CDT1, which is required for MCM2-7 chromatin loading, was dramatically lower in TSCs compared to iPSCs (Fig. 1D). Collectively, these data predicted that TSCs might have a lower licensed origin density relative to iPSCs, thus impacting DNA replication dynamics.

To test this, we used the single-molecule DNA fiber assay to first compare replication fork speed in TSCs and iPSCs under unperturbed conditions. This assay involves sequentially incubating cells with two thymidine analogs, CldU followed by IdU (Fig. 1E). Track lengths were significantly longer and replicating forks progressed faster in TSCs relative to iPSCs (Fig. 1E-G). Consistent with reduced origin licensing, both TSC lines exhibited significantly longer inter-origin distances (IODs) than those of the iPSCs (Fig. 1H, I). Taken together, these findings indicate that TSCs and iPSCs have distinct DNA replication dynamics, with TSCs displaying reduced origin licensing and faster fork progression, which could potentially contribute to their differences in the sensitivity to replication stress.

### Unlike iPSCs, TSCs respond poorly to acute replication fork stalling

In ESCs, mechanisms are in place to protect stressed replication forks in the presence of endogenous or exogenous genotoxic agents. For example, fork progression is slow in mouse ESCs and frequently reversed or restarted if stalled ^25^. Exposure to hydroxyurea (HU), a ribonucleotide reductase inhibitor that induces RS by depleting nucleotide pools, promotes DO firing in mouse ESCs ^23^. To investigate whether such mechanisms exist in TSCs, we challenged cells with high-dose (2mM) HU for 2 hours to induce acute replication fork stalling, followed by sequential analog labeling of nascent DNA after HU removal. We then quantified restarted forks, stalled/terminated forks, and newly fired origins to evaluate replication restart and DO activation (Fig. 2A).

**Fig. 2.**
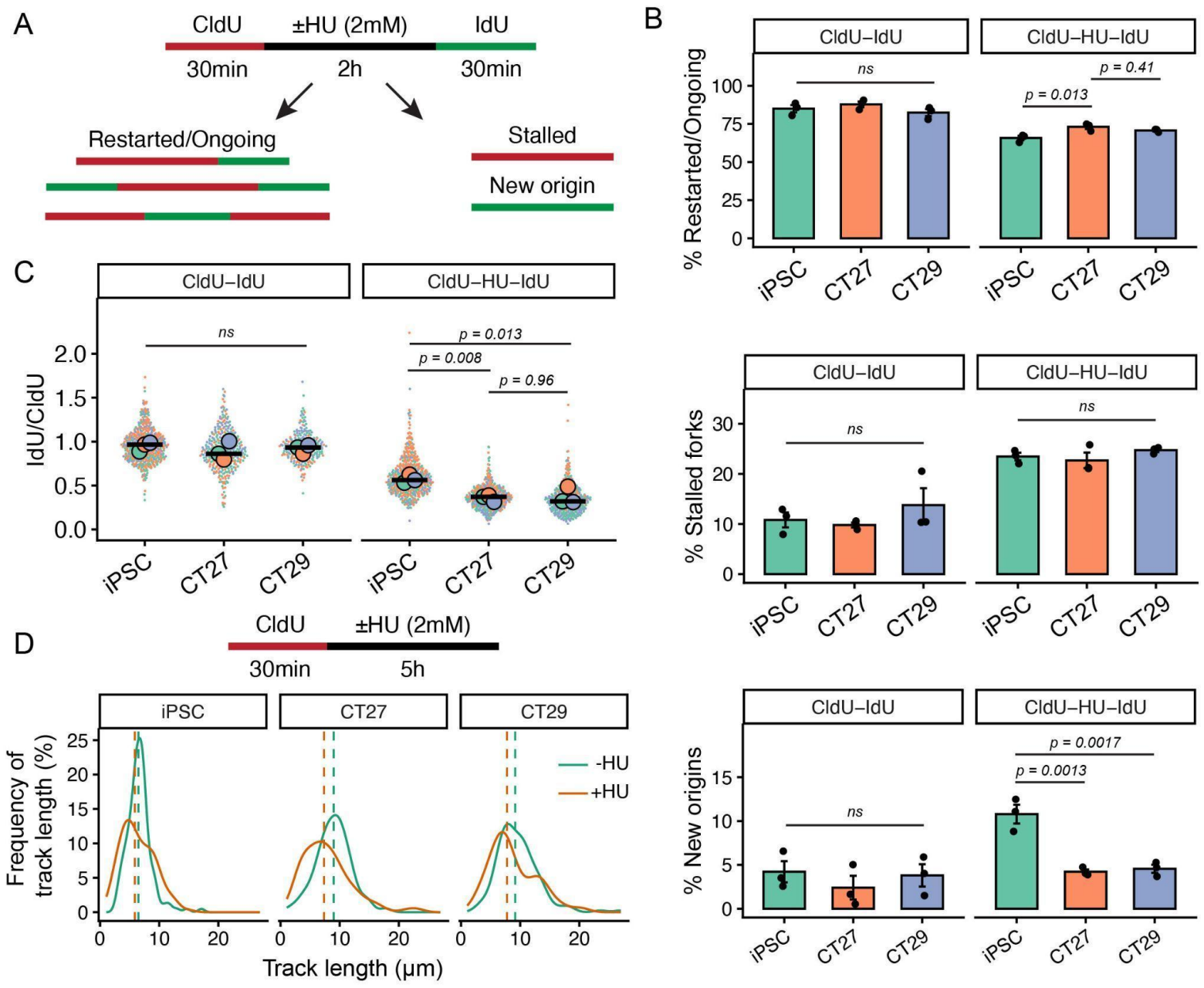
TSCs are sensitive to acute DNA replication stress. (A) Experimental scheme for assessing the effect of acute replication fork stalling. Cells were sequentially pulsed with CldU, treated with 2 mM hydroxyurea (HU) for 2 h, and, following HU washout, pulsed with IdU for 30 min before collection for DNA fiber analysis. (B) Bar plot showing the percentages of restarted/ongoing forks, stalled/terminated forks, and new origins with or without fork stalling with HU. (C) IdU/CldU tract length ratios in iPSCs, CT27, and CT29, with or without HU treatment between the CldU and IdU pulses. (D) Top: Experimental scheme. Cells were pulsed with CldU for 30 min, followed by incubation with or without 2 mM HU for 5 h before collection for DNA fiber analysis. Bottom: Distributions of CldU tract lengths in iPSCs, CT27, and CT29 with or without HU treatment. Statistics for (B) and (C were performed with two-way ANOVA followed by Tukey’s adjusted pairwise comparison.

The fractions of restarted/ongoing forks were similar in human iPSCs and TSCs before (CldU-IdU) and after HU treatment (CldU-HU-IdU) (Fig. 2B). When released from HU, the percentages of stalled/terminated forks were also similar between these cell types (Fig. 2B), suggesting that high-dose HU exhibited similar global DNA replication inhibitory effects in these cells. TSCs activated new origins to some degree after the HU release, but the number of newly fired origins were significantly higher (∼2 fold) in iPSCs (Fig. 2B). Furthermore, IdU/CldU ratios in both cell types were markedly reduced following HU treatment but were significantly lower in TSCs than in iPSCs (Fig. 2C). To assess fork protection in TSCs and iPSCs, we pulse-labeled cells with CldU followed by prolonged fork stalling (5 hours with 2mM HU), and measured CldU track lengths (Fig. 2D). After HU treatment, the CldU track length distribution shifted toward shorter tracks in both TSC lines while the median track length stayed largely unchanged in iPSCs (Fig. 2D). Taken together, these data indicate that although TSCs do have the capacity to activate DOs and are able to resume DNA synthesis after acute fork stalling, they are less efficient than iPSCs in restarting and protecting stalled replication forks. This may contribute to their greater sensitivity to acute replication stress.

### TSCs preserve replication checkpoints and are sensitive to prolonged DNA replication stress induced by HU

We next compared the effects of prolonged HU exposure on DNA replication and RS responses in TSCs and iPSCs. We treated cells with low dose HU (100µM and 400µM) for 24 hours, and measured DNA synthesis by pulse labeling cells with EdU followed by cell cycle analysis using flow cytometry. Both 100µM and 400µM HU treatment moderately inhibited DNA replication in iPSCs, as shown by approximately 25% and 50% reductions in mean S-phase EdU intensity, respectively, with a slight increase in the S-phase population (Fig. 3A, B). TSCs, on the other hand, exhibited more dramatic inhibition of DNA synthesis. In 400µM HU-treated TSCs, there is a near absence of cells progressing into G2/M phase in both TSC lines, and a dramatic abrogation of DNA synthesis as indicated by inefficient EdU incorporation (Fig. 3A). Mean S-phase EdU intensities dropped by approximately 50% and 75% in 100µM and 400µM HU respectively in both TSC lines, and there was a significant accumulation in S-phase, especially with the 400µM HU treatment (Fig. 3B).

**Fig. 3.**
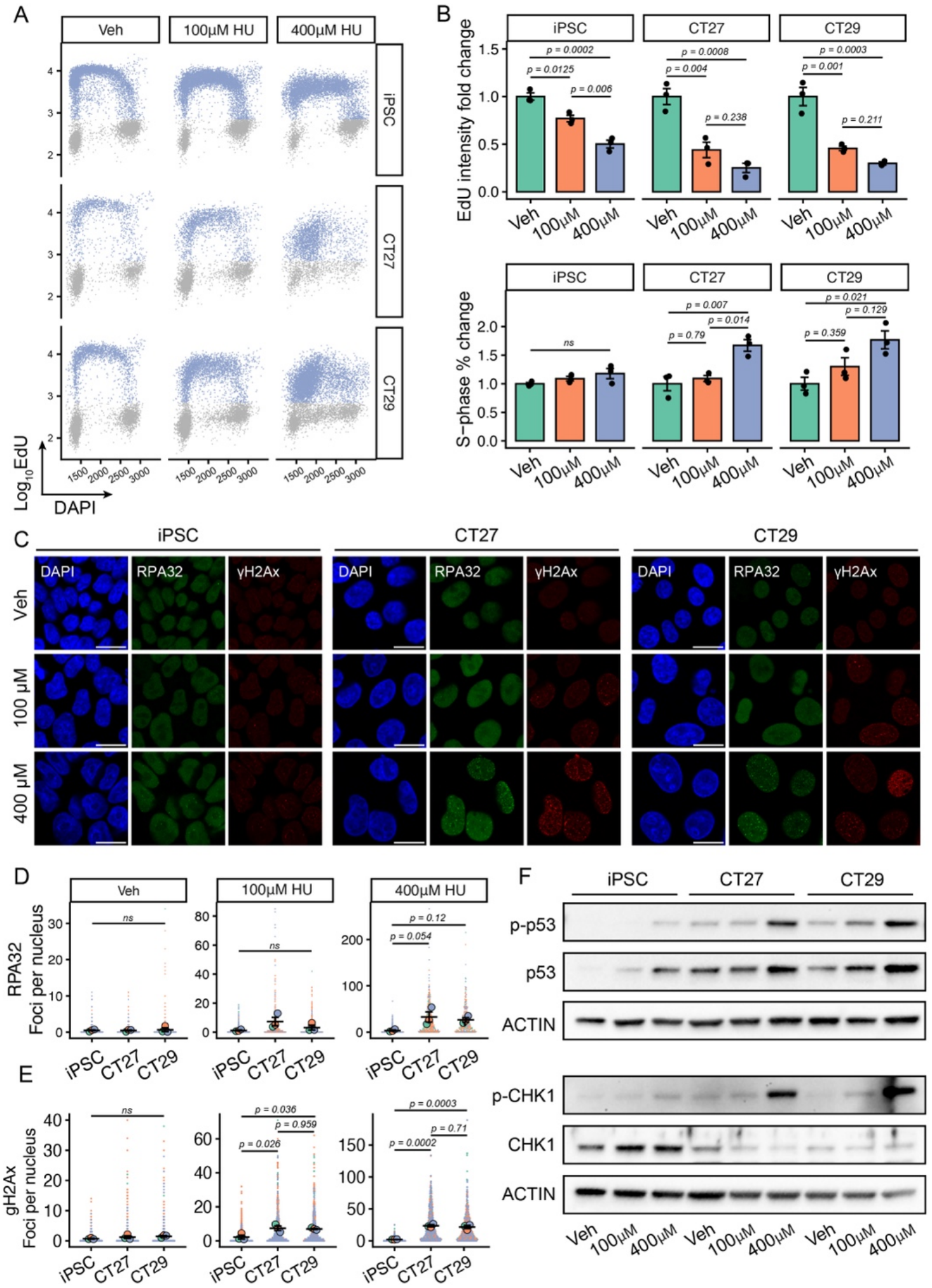
TSCs are sensitive to prolonged HU-induced replication stress. (A) Flow cytometry analysis of EdU pulse-labeled cells. Cells were treated with indicated doses of HU for 24h, then pulsed with EdU for 30 minutes immediately prior to collection. (B) Top: bar plots showing S-phase EdU intensity fold change in iPSC and TSC lines treated with HU relative to vehicle (Veh). Bottom: bar plot of S-phase percent change relative to Veh in iPSCs and TSC lines that were treated with HU. (C) Immunofluorescence staining of RPA32 and *γ*H2Ax. Scale bar: 10µm. (D) Quantification of RPA32 foci per nucleus. (E) Quantification of *γ*H2Ax foci per nucleus. (F) Western blot analysis of p-p53 (S15), total p53, p-CHK1 (S345) and total CHK1 in HU treated cells. Statistics for (B), (D) and (E) were performed with two-way ANOVA followed by Tukey’s adjusted pairwise comparison.

During RS, fork stalling causes uncoupling of DNA polymerase and DNA replicative helicase, exposing extended regions of single-strand DNA (ssDNA) ^29^. The exposed ssDNA is rapidly coated by replication protein A (RPA), which protects stalled forks and recruits replication checkpoint proteins ^12^. Given the robust inhibition of DNA synthesis by HU in TSCs, we next assessed the degree of RS and DNA damage by RPA32 and *γ*H2Ax immunostaining. Whereas little to no RPA32 foci were present in iPSC or TSC lines in normal culture conditions, HU treatment (400µM) triggered a significant increase in TSCs relative to iPSCs (Fig. 3C, D). Similarly, whereas basal *γ*H2Ax focus numbers were similar between TSCs and iPSCs, HU treatment caused significantly higher numbers of *γ*H2Ax foci in TSCs, and drastically so with 400µM HU treatment such that some cells exhibited pan-nuclear *γ*H2Ax staining (Fig. 3C, E).

Consistent with the elevated RS and DNA damage, both TSC lines showed a dose-dependent increase in the protein levels of phosphorylated TP53 (hereafter p53, encoded by the *TP53* gene) at S15, total p53 and phosphorylated CHEK1 (hereafter CHK1, encoded by *CHEK1* gene) at S345, indicating activation of DNA damage checkpoints (Fig. 3F). Although total p53 levels also increased in iPSCs at the higher HU dose, phospho-p53 and phospho-CHK1 were lower than in TSCs exposed to the same HU concentrations. Together, these data suggest that TSCs retain DNA damage checkpoints and mount a stronger checkpoint response to HU-induced RS compared to iPSCs.

### Reduced MCM4 and BRCA1 increases TSC sensitivity to RS

Mice homozygous for the hypomorphic *Mcm4* allele *Chaos3*, which induces GIN by destabilizing the replicative helicase and reducing dormant origins, exhibit placentation defects and embryonic semilethality when combined with heterozygosity for mutations in other MCM2–7 components ^11,30^. Moreover, *Mcm4^Chaos3/Chaos^*^3^ mouse TSCs were difficult to derive and maintain in an undifferentiated state ^11,22^. Mouse embryos lacking *Brca1*, which functions in DNA repair and replication fork maintenance, exhibit embryonic lethality and lack diploid trophoblast cells ^31^.

To determine the impact of reduced *MCM4* or *BRCA1* on DNA replication dynamics in human TSCs, we used CRISPR interference (CRISPRi) to repress *MCM4* or *BRCA1*. We engineered CT27 cells to constitutively express dCas9–KRAB and introduced lentiviral vectors expressing sgRNAs targeting the transcription start site of either *MCM4* or *BRCA1*. RT-qPCR confirmed reduced expression of the target genes (Supplementary Fig. 1). We then assessed replication fork progression with or without HU-induced acute replication fork stalling (2 mM for 2 h) (Fig. 4A, top). In untreated cells, the percentage of stalled forks was significantly higher in both *MCM4*- and *BRCA1*-depleted cells, accompanied by modest decreases in the percentage of ongoing forks, although these decreases were not statistically significant (Fig. 4B).

**Fig. 4.**
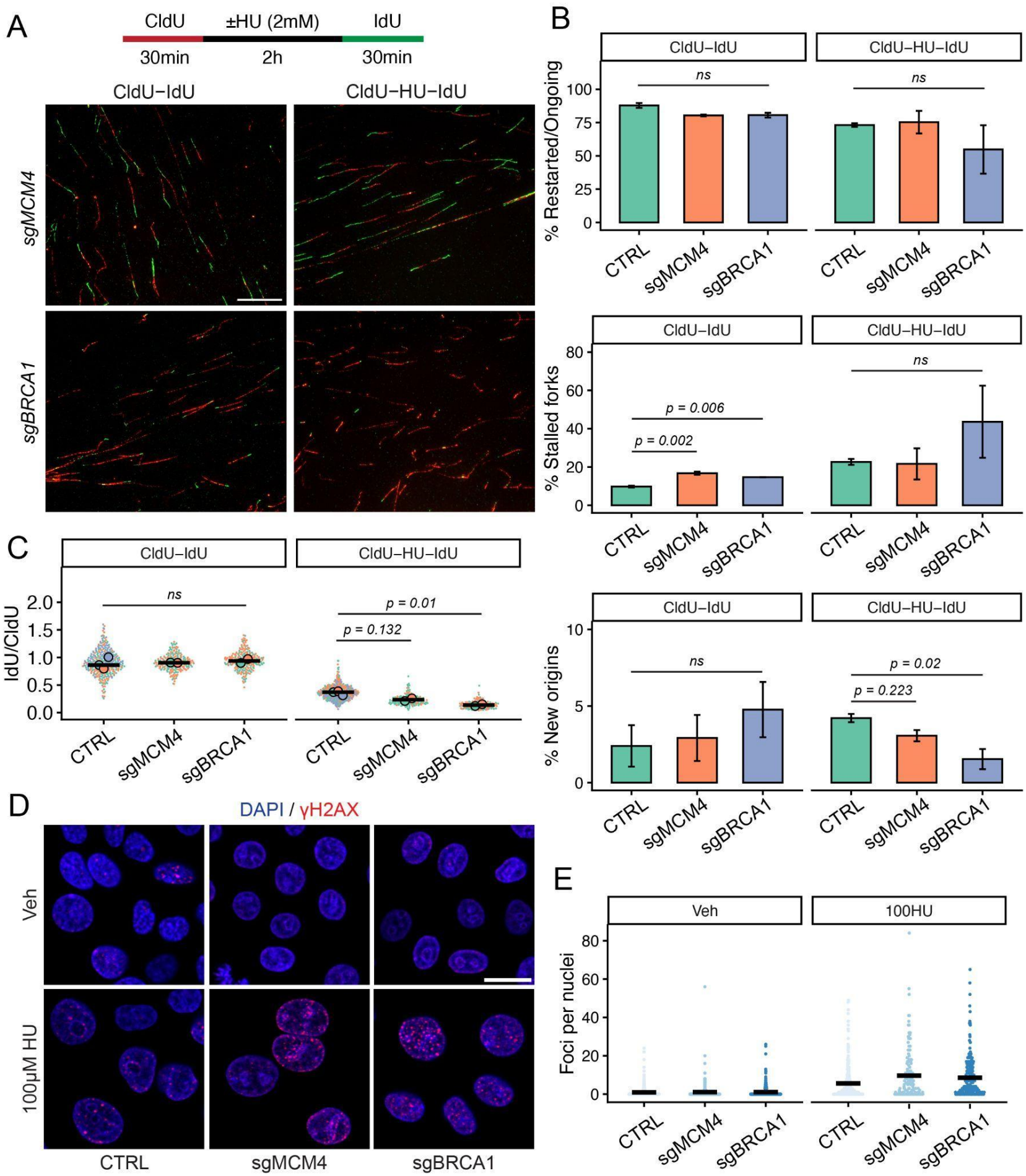
MCM4 and BRCA1 are essential for maintaining genomic stability in TSCs. (A) Top panel: schematic of DNA fiber assay design; cells were pulsed with CldU for 30 minutes followed by incubation in 2mM HU for 2h, then pulsed with IdU for 30min prior to spreading for DNA fibers. Bottom panel: representative images of DNA fiber assays in TSCs^dCas9-KRAB^ cells transduced with *MCM4* or *BRCA1* sgRNA. (B) Quantification of the percentage of restarted/ongoing forks, stalled/terminated forks, and the percentage of new origins in control TSCs or TSCs^dCas9-KRAB^ cells transduced with *MCM4* or *BRCA1* sgRNA. (C) IdU/CldU ratio of fibers from control TSCs or TSCs^dCas9-KRAB^ cells transduced with *MCM4* or *BRCA1* sgRNA. (D) Immunofluorescent staining of γH2Ax in Veh or 100µM HU treated TSCs^dCas9-KRAB^ transduced with *MCM4* or *BRCA1* sgRNA.(E) Quantification of γH2Ax foci per nuclei in. Statistics for (B) and (C) were performed with two-way ANOVA followed by Tukey’s adjusted pairwise comparison.

Neither knockdown significantly affected the percentage of newly fired origins under untreated conditions. Following HU treatment, *BRCA1* depletion significantly reduced new origin firing, whereas *MCM4* depletion had no significant effect (Fig. 4B). Furthermore, *BRCA1*-depleted cells exhibited significantly reduced IdU/CldU ratios following HU release (Fig. 4A, C), indicating impaired replication fork restart. *MCM4*-depleted cells also exhibited lower IdU/CldU ratios, although this difference was not statistically significant (Fig. 4A, C).

Interestingly, neither knockdown increased baseline DNA damage under standard culture conditions, as assessed by the number of *γ*H2AX foci (Fig. 4A, B). However, with prolonged low-dose HU (100 μM for 24h), both *MCM4-* and *BRCA1*-depleted TSCs exhibited significantly increased *γ*H2AX foci in (Fig. 4B). Collectively, these results indicate that reduced *MCM4* or *BRCA1* expression perturbs DNA replication dynamics in TSCs and increases their sensitivity to replication stress.

### Prolonged RS alters TSC transcriptional state

To determine whether prolonged RS has functional consequences in human TSCs, we treated CT27 and CT29 cells with 100 μM HU for 96 h and assessed their gene expression profiles by RNA-seq. Principal component analysis (PCA) showed clear clustering by treatment condition and cell line (Fig. 4A). Differentially expressed genes segregated into four clusters: clusters 3 and 4 comprised genes responsive to HU treatment within each cell line, whereas clusters 1 and 2 comprised genes that differed between CT27 and CT29 regardless of treatment (Fig. 4B). The latter consisted predominantly of sex chromosome–linked genes, consistent with the derivation of these cell lines from male and female first-trimester placentas ^4^. We next performed Gene Set

Enrichment Analysis (GSEA) ^32^ to identify pathways altered under prolonged RS. Both HU-treated cell lines showed significant enrichment of gene sets associated with inflammatory responses, including interferon-γ and interferon-α responses, as well as the p53 pathway (Fig. 4C). In contrast, gene sets associated with the G2/M checkpoint, E2F targets, and MYC targets were significantly underrepresented (Fig. 4C). Consistent with the impaired DNA replication and cell cycle exit observed after 24 h of moderate-dose HU treatment (Fig. 3A, B), leading-edge analysis identified significant downregulation of genes involved in DNA replication (*MCM2* and *MCM6*) and the spindle assembly checkpoint (*CDC20* and *MAD2L1*) following 96 h of HU treatment (Supplementary Fig. 2A).

We next performed leading-edge analysis of the p53 pathway, which was among the top 10 positively enriched pathways shared by CT27 and CT29. *CDKN1A*, which encodes the cell cycle checkpoint regulator p21, was significantly upregulated in HU-treated TSCs (Fig. 5D). Interestingly, *SDC1*, a known STB marker, was among the top 20 significantly upregulated genes in the p53 pathway (Fig. 5D). Based on this observation and our previous finding that mouse TSCs exposed to chronic RS exhibit premature differentiation ^22^, we compared the expression of published trophoblast markers ^4,33,34^ in HU treated human TSCs. While *GATA3* and *TP63* expression remained unchanged, other trophoblast stemness markers, including *TEAD4* and *PEG10*, were significantly downregulated after 96 h of HU treatment (Fig. 5E). Among the EVT markers examined, HLA-G expression remained relatively unchanged, and *NOTUM* showed a downward trend that did not reach statistical significance, whereas *ITGA5* and *LRRC32* were significantly upregulated. In contrast, the STB enriched genes, such as *CGA, CYP19A1, SDC1,* and *ERVV-1*, were all significantly upregulated > sixfold in HU-treated TSCs (Fig. 5E). These results suggest that prolonged RS induced by HU treatment in TSCs alters transcriptional state favoring STB identity.

**Fig. 5.**
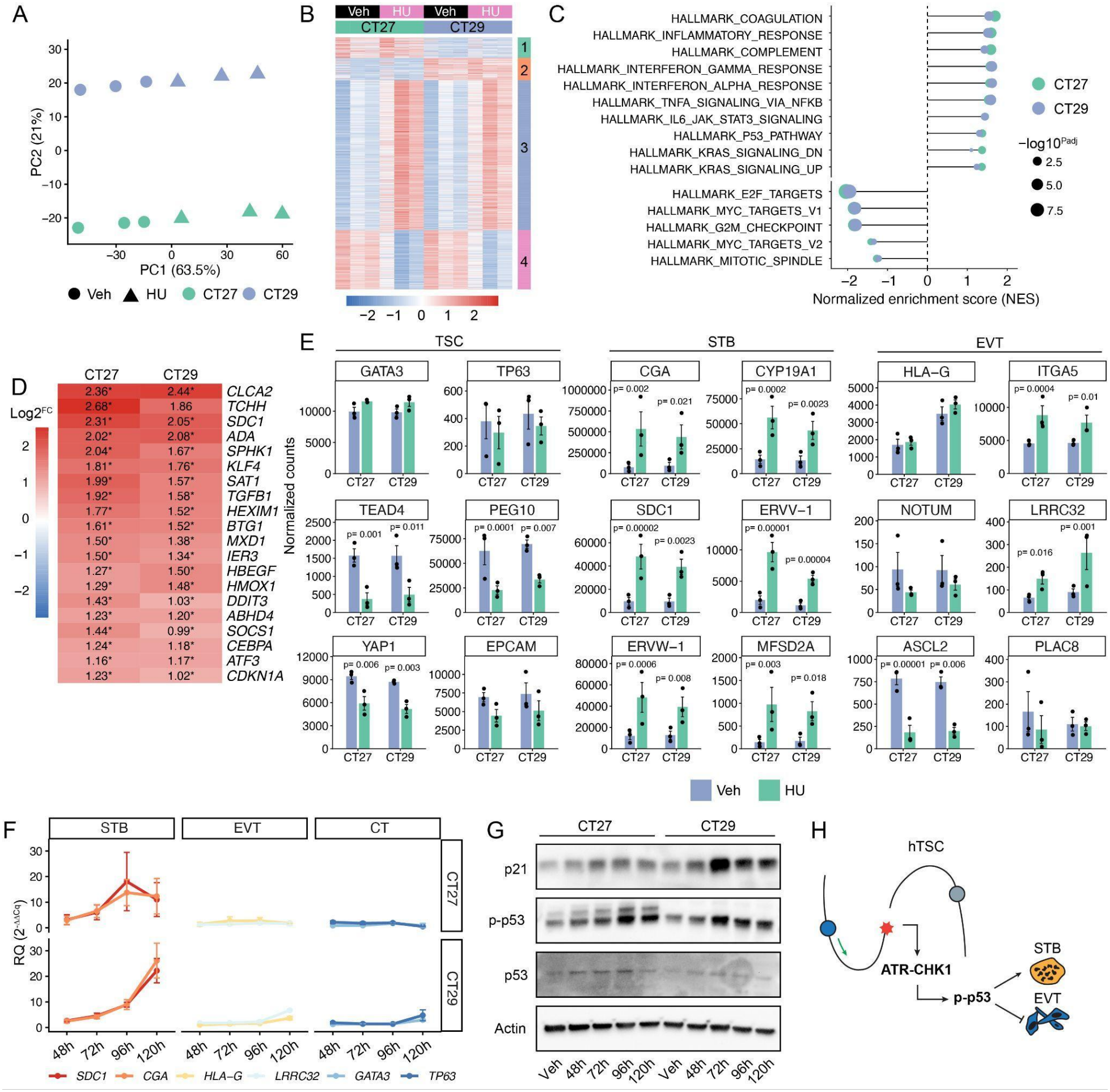
HU-induced replication stress alters trophoblast transcriptional programs. (A) PCA of bulk RNA-seq samples from CT27 and CT29 TSCs treated with vehicle or HU. (B) Heatmap of the 2,000 most variable, row-scaled genes; rows were grouped into four clusters. (C) GSEA analysis of Hallmark pathways comparing HU versus vehicle within each cell line. (D) Log2 fold changes of selected HALLMARK_p53_PATHWAY leading-edge genes; asterisks indicate *p-adj < 0.05*. (E) Normalized counts for selected TSC, STB, and EVT markers. Bars show mean normalized count, error bars indicate SEM and dots indicate individual replicates. *p-adj* were shown. (F) RT-qPCR analysis of trophoblast markers over time. (G) Immunoblotting of p21, phosphorylated p53, total p53, and Actin. (H) Proposed model of HU-induced ATR–CHK1–p53 signaling and altered trophoblast differentiation.

To validate the bulk RNA-seq results, we performed RT-qPCR on selected trophoblast markers in TSCs collected after 48, 72, 96, and 120 h of HU treatment. Expression of the TSC markers *GATA3* and *TP63* remained largely unchanged (Fig. 5F). The EVT markers, *HLA-G* and *LRRC32*, showed a modest increase in CT29 at later time points, whereas no appreciable changes were observed in CT27. By contrast, the expression of the STB markers *CGA* and *SDC1* increased markedly over time in both HU-treated TSC lines (Fig. 5F). Furthermore, this increase was accompanied by TP53 activation, as seen by the accumulation of p21 and p-p53 proteins during the HU treatment time course (Fig. 5G) without the induction of cell death as shown by TUNEL staining (Supplementary Fig. 2B). Together, these data suggest that HU-induced RS is associated with DNA damage checkpoint activation and the induction of STB-like transcriptional programs in TSCs.

## Discussion

Many genes involved in genome maintenance, especially DNA replication, cause embryonic lethality when knocked out in mice, hindering efforts to understand the potential lineage-specific impacts of GIN during development. Our previous findings on the lineage-specific roles of MCMs in mouse trophoblast cells ^22^ prompted us to investigate the differences in DNA replication dynamics and/or responses to RS between human embryonic and trophoblast lineages. We found that replication fork speed, which is inversely related to the number of licensed origins ^17,35,36^, is inherently faster in human TSCs than in iPSCs and that TSCs indeed have a lower origin density, indicated by lower levels of chromatin-bound MCM2–7 and greater inter-origin distances (Fig. 1). Although the iPSC and TSC lines used in this study are not isogenic, MCMs transcript levels decline during PSC-to-TSC differentiation in an isogenic system and reach levels comparable to those in TSC lines derived from different individuals ^26^ (Fig. 1A). These findings suggest that TSCs have a reduced capacity to safeguard genome integrity under RS compared with ESCs, which utilize abundant dormant origins and rapid origin licensing for genome maintenance ^15,23,24,36,37^. Consistent with this possibility, reducing *MCM4* expression sensitized TSCs to RS (Fig. 4) as well as in mice ^22^.

The downregulation of many genome maintenance genes during the differentiation of naive hPSCs into TSCs ^26^ raises the possibility that TSCs have a less stringent replication checkpoint, which could contribute to the GIN phenotypes observed in trophoblast cells *in vivo* and *in vitro* ^2,38^. Nevertheless, TSCs retained a functional DNA replication checkpoint and mounted stronger checkpoint activation as evidenced by cell cycle exit following moderate HU exposure (Fig. 3A), increased activation (phosphorylation) of CHK1 and p53 as well as increased p21 mRNA (*CDKN1A*) and protein levels following prolonged HU exposure (Fig. 5G), and finally RPA recruitment (Fig. 3C, D). Despite this checkpoint response, total CHK1 levels remained lower in TSCs than in iPSCs. Additionally, because CHK1 signaling regulates both the intra-S-phase checkpoint and replication origin firing ^39–41^, differences in basal CHK1 levels may contribute to the differential capacity of TSCs and iPSCs to activate new origins following release from fork stalling (Fig. 2B). Thus, limited activation of new origins in TSCs, rather than a lack of checkpoint activation *per se*, may impair the completion of DNA replication under RS, allowing under-replicated regions to persist into mitosis and thereby increasing the risk of chromosome segregation errors and chromosomal instability. Whether increased CHK1 activity drives the change in cell fate remains to be determined.

The downstream consequences of checkpoint activation on cell state may also differ between ESCs and TSCs. Whereas checkpoint signaling in ESCs supports replication fork stabilization and dormant origin activation to sustain proliferation and stemness ^23–25^, checkpoint activation in TSCs may favor commitment to a differentiation program over stemness maintenance (Fig. 5H). Consistent with this possibility, mouse TSCs with increased GIN and checkpoint activation exhibited premature differentiation and loss of stemness ^22^. With either HU-induced RS or direct blockage of G1-S transition by a CDK4/6 inhibitor, human TSCs exhibited an STB-like transcriptional program associated with the extent of p53 activation (Fig. 5F, G), supporting a proposed role for p53-mediated cell cycle arrest in promoting STB lineage commitment ^42^.

HU depletes the dNTP pool by inhibiting RNR, which in turn diminishes DNA replication. The differential sensitivity of iPSCs and TSCs to HU may therefore reflect differences in nucleotide availability or metabolism. While nucleoside supplementation reduced replication stress phenotypes in iPSCs ^43,44^, whether a similar approach would alleviate GIN phenotypes in the placenta needs further exploration. Nevertheless, similar to TSCs, replication stress induced by *MCM2* depletion or depletion of nucleotide pools in hematopoietic stem cells promoted differentiation ^45^. Together, these observations raise the possibility that developmental potency may influence how stem cells respond to replication stress.

Information on changes in DNA replication dynamics in human preimplantation embryos remains limited, although RS during the first cleavage cycle has been shown to induce chromosomal instability ^46^. In mice, fork speed and inter-origin distance increases as embryos progress from cleavage to blastocyst stages, with related developmental changes reported in flies and frogs ^46–50^. In addition, replication fork speed influences cell fate in ESCs, with reduced fork speed promoting a transition toward developmentally earlier states, such as the 2-cell-like state ^47^. Thus, developmentally programmed differences in DNA replication dynamics between embryonic and extraembryonic cells may influence their susceptibility to RS and GIN, thereby shaping their developmental outcomes under endogenous or exogenous genotoxic stress. Further studies are needed to determine whether these lineage-specific differences occur *in vivo*.

## Material and Methods

### Cell culture and treatment

The iPSC line KOLF2.1J was acquired from The Jackson Laboratory and maintained using StemFlex medium (Gibco, A3349401) on Matrigel (Corning, CLS354277-1EA) coated plates. Cells were split every two or three days using ReLeSR (Stem Cell Technologies, 100-0484) for routine passaging. For single-cell passaging, cells were dissociated with ACCUTASE (Stem Cell Technologies, 07922), and 1µM Y27632 (Axon, 1683) was added to the StemFlex medium when plating.

TSCs were acquired from the RIKEN cell bank. Both TSCs lines (CT27 and CT29) were maintained with media consisting of DMEM/F12 (Gibco, 11320033), 1% knockout serum (Gibco, 10828028), 0.5% penicillin-streptomycin (Gibco, 15140122), 0.3% BSA (Tribioscience, TBS8031), 20µM Ascorbic acid (Sigma-Aldrich, A92902), 1% ITS-X (Gibco, 51500056), 0.1mM beta-mercaptoethanol, 50ng/ml human EGF (Sigma-Aldrich, E9644), 5µM Y27632 (Axon, 1683), 2µM CHIR99021 (Axon, 1386), 1µM SB431542 (Selleckchem, S1067), 0.5µM A83-01 (Axon, 1421), and 0.8mM Valproic acid. The media was changed every 2 days. Cells were passaged 1:4 - 1:8 using 1:1 diluted TyrpLE in PBS for 10 minutes at 37°. Cells were maintained on iMatrix-511 (Amsbio, AMS.892-012) coated plates. All cells were cultured in 5% CO_2_ at 37 °C.

### CRISPRi knockdown of MCM4 and BRCA1

sgRNAs targeting the transcription start sites of *MCM4* or *BRCA1* were cloned into the pXPR_050 vector using oligos listed in Table 1. To generate TSCs stably expressing dCas9–KRAB, the mCherry coding sequence was inserted downstream of the P2A sequence in the pLX_311-KRAB-dCas9 vector and was validated by sequencing prior to virus packaging. CT27 cells were transduced with lentiviral particles encoding dCas9–KRAB and mCherry. Following transduction, mCherry-positive cells were isolated by fluorescence-activated cell sorting, and dCas9 expression was confirmed by immunoblotting. These cells were subsequently transduced with sgRNA-expressing lentiviral particles and selected with 2 µg/mL puromycin. Lentiviral particles were produced by co-transfecting HEK293 cells with the packaging plasmids pMD2.G and psPAX2, together with either the modified pLX_311-KRAB-dCas9 vector or an sgRNA-expressing pXPR_050 vector.

### DNA fiber assays

When reached 70-80% confluent, cells were first pulsed with 25µM 5-Chloro-2′-deoxyuridine (Sigma-Aldrich, C6891) for 30 minutes followed by 250µM 5-Iodo-2′-deoxyuridine (Sigma-Aldrich, I7125) for 30 minutes at 37°C. Cells were then immediately dissociated, washed once and resuspended with 1ml of ice-cold PBS.

DNA fibers were obtained from either fiber spreading or fiber combing methods. Fiber spreading was performed as previously described with minor modifications ^51^. Briefly, 2µl of cell suspension was pipetted onto NewSilane Adhesive Microscope Slides (NEWCOMER SUPPLY, 5070) and allowed to dry at room temperature for 6-7 minutes followed by cell lysis using 6.5µl spreading buffer (200 mM Tris-HCl, 40 mM EDTA, 0.5% SDS buffer, pH 7.4). After sitting exactly 2 minutes, fiber stretching was performed by tilting the slides at a 25°-30° angle until the droplet spread the length of the slide (between 3-5 minutes). Fiber spreads were fixed with methanol:acetic acid (3:1) for 10 minutes at room temperature.

Fiber combing was performed using a Genomic Vision FiberComb (MCS-001) following the manufacturer’s protocol with minor modifications. Briefly, cells were pulsed with thymidine analogs as described earlier, and 1X10^6^ cells/sample were used to prepare the low melting point agarose plugs. Plugs were treated with Proteinase K for 18h at 50°C followed by 4 extensive washes in TE buffer (10 mM Tris-HCL, 1 mM EDTA pH=8), 1 hour for the first three times and 3 hours for the last wash. Plugs were then melted at 68°C for 20 minutes immediately followed by treatment with β-agarase at 42°C overnight. Fibers were combed onto silanized coverslips (Genomic Vision, COV-002), then baked at 65°C for 2 hours before immunostaining.

Slides were blocked with 1% BSA in PBST (0.1% Tween-20) for 1 hour at room temperature prior to incubation with primary antibodies rat anti-BrdU antibody [BU1/75 (ICR1)] (Abcam, ab6326; 1:500) and mouse monoclonal anti-BrdU (BD Bioscience, 347580; 1:500) at 4°C overnight followed by detection with Alexafluor conjugated secondary antibodies. Fibers were imaged using Zeiss Axio Imager epifluorescence microscope at 100x magnification.

### Western blotting

For whole cell lysates, cells were trypsinized (Gibco; 12-604-021) and washed twice with ice cold 1X PBS. The cells were then lysed in RIPA buffer supplemented with 1X Complete Mini Protease Inhibitor Cocktail (Roche; 11836170001) and PhosSTOP Phosphatase Inhibitor Cocktail (Roche; 4906845001).

Extraction of chromatin bound proteins were performed as previously described^52^. Briefly, cells were trypsinized and washed twice in ice-cold PBS before resuspending in Buffer A (10mM HEPES pH7.9, 10mM KCl, 1.5mM MgCl2, 340mM sucrose, 10% glycerol, 1mM DTT and 0.1% Triton X-100) supplemented with protease and phosphatase inhibitor cocktail. Nuclear fractions were pelleted down by centrifuging at 1,300g x 4min at 4°C. The nuclear fractions were further extracted with Buffer B (3mM EDTA, 0.2mM EGTA, 1mM DTT) supplemented with protease and phosphatase inhibitor cocktail on ice for 30 minutes and centrifuged 1,700g x 4min at 4°C to pellet down the chromatin fraction. Chromatin bound proteins were further extracted using RIPA buffer supplemented with protease and phosphatase inhibitor cocktail.

Protein lysates were sonicated (Fisher Scientific, probe sonicator) at 25% amplitude for 3 × 10-second. Protein concentrations were determined using BCA assay and equal amounts of proteins were loaded onto the Novex Tris-Glycine 4–20% Mini Protein Gel (Invitrogen; XP04200BOX) after denaturing at 95°C for 5 minutes. Proteins were then transferred onto a PVDF membrane. Immunoblotting was performed using primary and secondary antibodies listed in Table 2.

### EdU pulse labeling

Cells were pulsed with 10µM EdU for 30 minutes prior to trypsinization and collection. Cells were then washed twice in ice-cold PBS before fixing with 4% paraformaldehyde at room temperature for 10 minutes. Cells were permeabilized with 0.1% Triton X-100 in PBS for 15 minutes followed by EdU labeling of cells in 500µl labeling solution (1X PBS supplemented with 1mM CuSO_4_, 2µM AZDye 488 Azide (Vector laboratories, CCT-1275-1)), 100mM ascorbic acid at room temperature for 30 minutes. Cells were then washed three times with 1% BSA in PBS. Nuclei were counterstained with DAPI prior to analysis of cells on a BD FACSymphony A3 Cell Analyzer.

### Immunofluorescence

Cells were grown on iBidi µ-Slide 8 Wells (iBidi; 80826) and were collected at 75% confluency. Cells were fixed with 4% PFA at room temperature for 10 minutes, washed twice with PBS followed by blocking in 3% goat serum in 0.3% Triton-X100, 1% BSA and 1X PBS for 1 hour at room temperature. Cells were then incubated with primary antibodies at 4°C overnight followed by secondary antibody incubation at room temperature for one hour. Cells were then counterstained with DAPI. Antibodies and their dilutions were listed in the reagents table.

### Bulk RNA-Seq and data analysis

TSCs treated with HU were snap-frozen upon collection and subjected to total RNA extraction using TRIzol reagent (Invitrogen; 15596026). RNA samples from three biological replicates for each cell line and treatment were submitted to the Cornell Transcriptional Regulation & Expression Facility (TREx) for polyA-selected Illumina RNA sequencing. At least 20 million raw sequencing reads were generated per sample. Sequencing data were processed using the TREx bioinformatics pipeline (https://github.com/bixBeta/nextflow/tree/main/modules). Briefly, raw FASTQ files were processed using Trim Galore v0.6.10 (github.com/FelixKrueger/TrimGalore) to remove adapter sequences and low-quality bases and to filter out short reads. The trimmed reads were subsequently aligned to the reference genome GRCh38 using STAR v2.7.11b ^53^. For gene expression profiling, raw count matrices were generated using STAR with the --quantMode GeneCounts option, and differential gene expression analysis was performed using DESeq2 v1.54 ^54^. Either normalized count or Log_2_FC from DESeq2 were plotted for graphs.

Publicly available bulk RNA-seq data were obtained from the Gene Expression Omnibus (GEO), accession GSE144994 ^26^. Raw count matrices were downloaded directly from the GEO series record. Samples corresponding to naive pluripotent stem cells (nPSCs), and their differentiation from days 1–3 (nD1–D3) to cytotrophoblasts at passages 3 (nCT_p3) and 10 (nCT_p10), as well as the placenta-derived CT30 cell line ^4^ were retained for gene expression analysis. Counts were normalized using DESeq2, and normalized counts for MCM2-7 were plotted.

GSEA was performed using the GSEA software (v4.4.0, GSEA Preranked mode) on all genes ranked by log2 fold change from DESeq2, against the MSigDB human hallmark (H) gene set collection ^55^, with gene sets restricted to 15–500 genes. Gene sets with FDR *q* < 0.05 were considered significantly enriched.

### RT-qPCR

Total RNA was extracted using TRIzol (Invitrogen; 15596026). 1 µg total RNA from each sample was treated with DNase I (BioLabs; M0303S) to remove genomic DNA prior to cDNA synthesis using qScript Reverse Transcriptase (QuantaBio; 84002). qPCR was performed using iTaq Universal SYBR Green Supermix in BioRad CFX96 Real-Time System using primers listed in the Table 1. The resultant Cq data was used to analyze fold change differences relative to the GAPDH control using the ΔΔCq method.

### Image acquisition

Immunostained cells were imaged using Zeiss 710 Confocal Microscope. Fibers were imaged using Zeiss Axio Imager epifluorescence microscope equipped with Zeiss Zen Blue version 3.0 software. Images were analyzed with ImageJ ^56^, and graphs were generated using R (version 4.6.1) or Adobe Illustrator.

## Acknowledgements

The authors thank W. Skarnes for the KOLF2.1J and advice on their culture. and J. Grenier from Cornell’s Genomics Facility at the Cornell Institute of Biotechnology for the RNA-seq experiments. We thank Dr. Robert Weiss and his lab members for their helpful comments on the manuscript. We also thank Cornell’s Imaging and Flow Cytometry cores. This work was supported by NIH grant 5R01HD107910 to JCS, and fellowships from the Lalor Foundation and the New York Stem Cell Foundation to MM.

---

**Supplementary Fig. 1.**
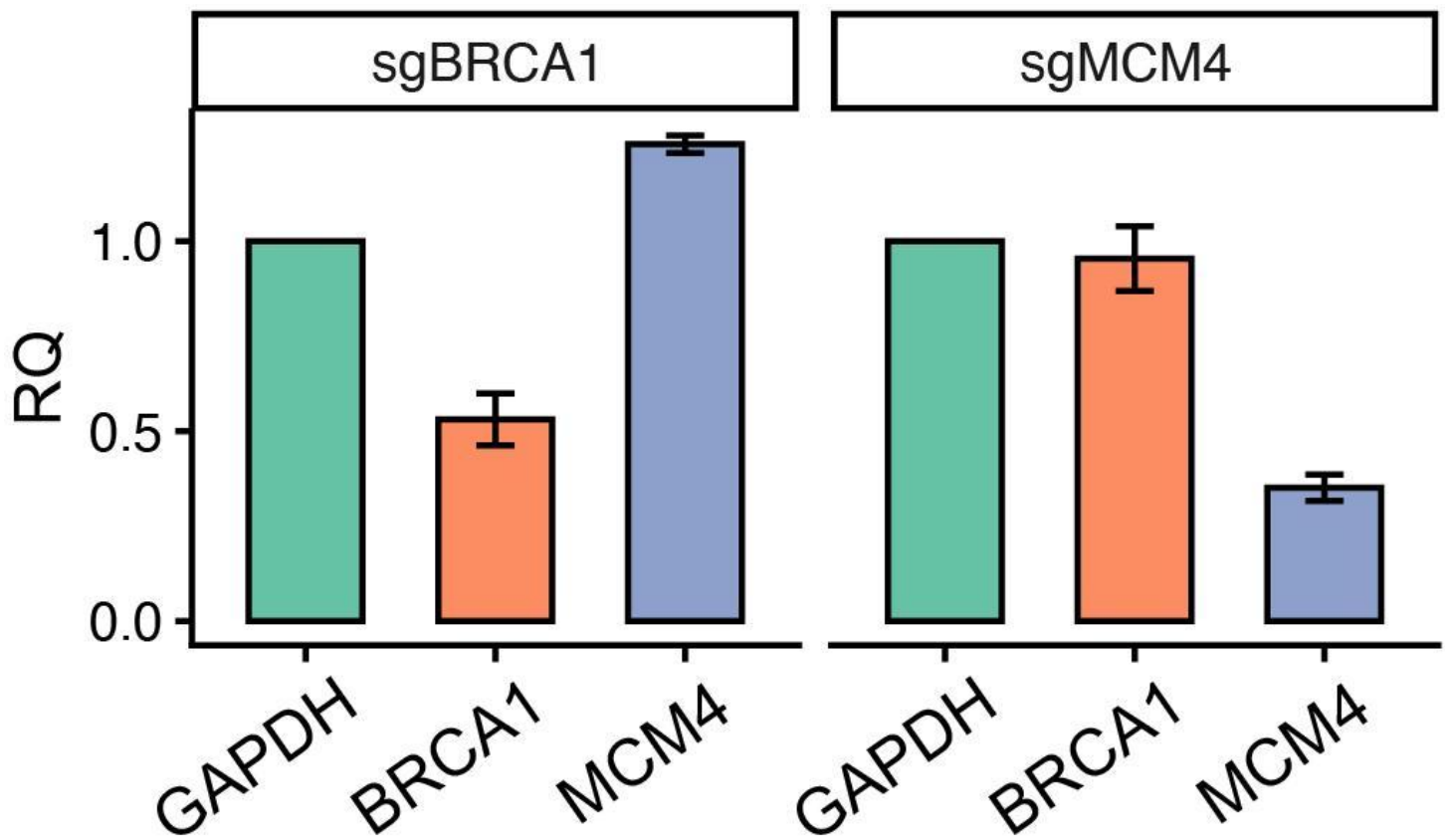
Expression of *MCM4* and *BRCA1* in TSCs^dCas9-KRAB^ cells transduced with MCM4 or BRCA1 sgRNA.

**Supplementary Fig. 2.**
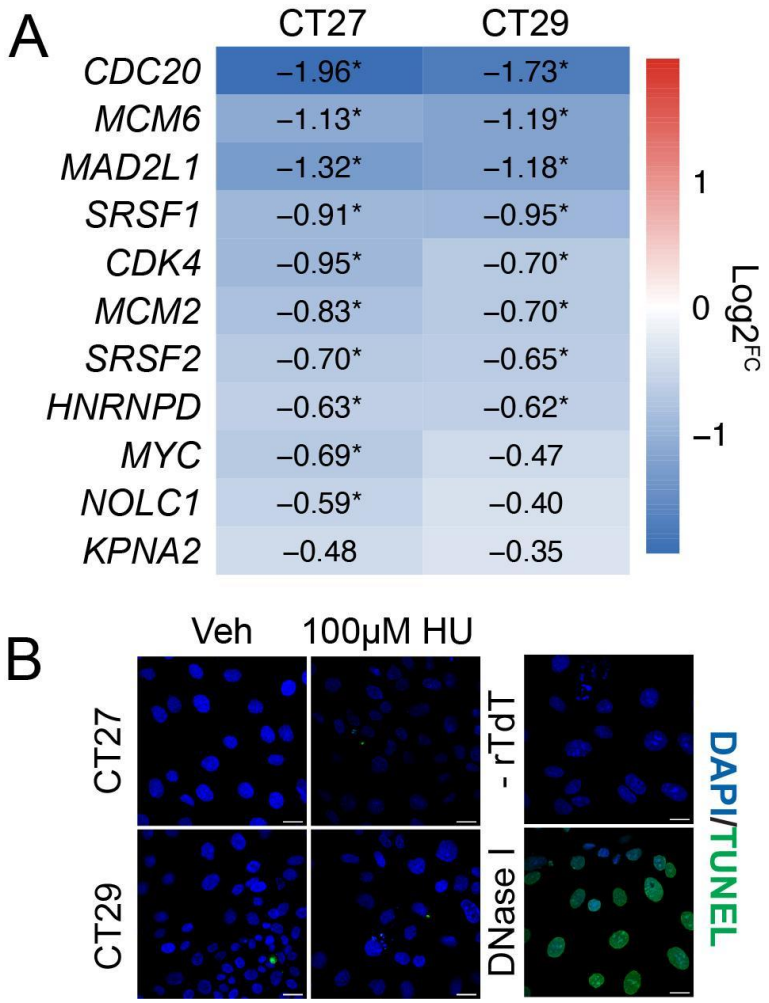
(A) Log₂ fold changes in the top 10 leading-edge genes shared among significantly under-represented pathways in HU-treated TSC lines. Asterisks indicate *p-adj* < 0.05. (B) TUNEL assay in TSCs treated with 100 μM HU for 72 h.

**Supplementary Table 1.**
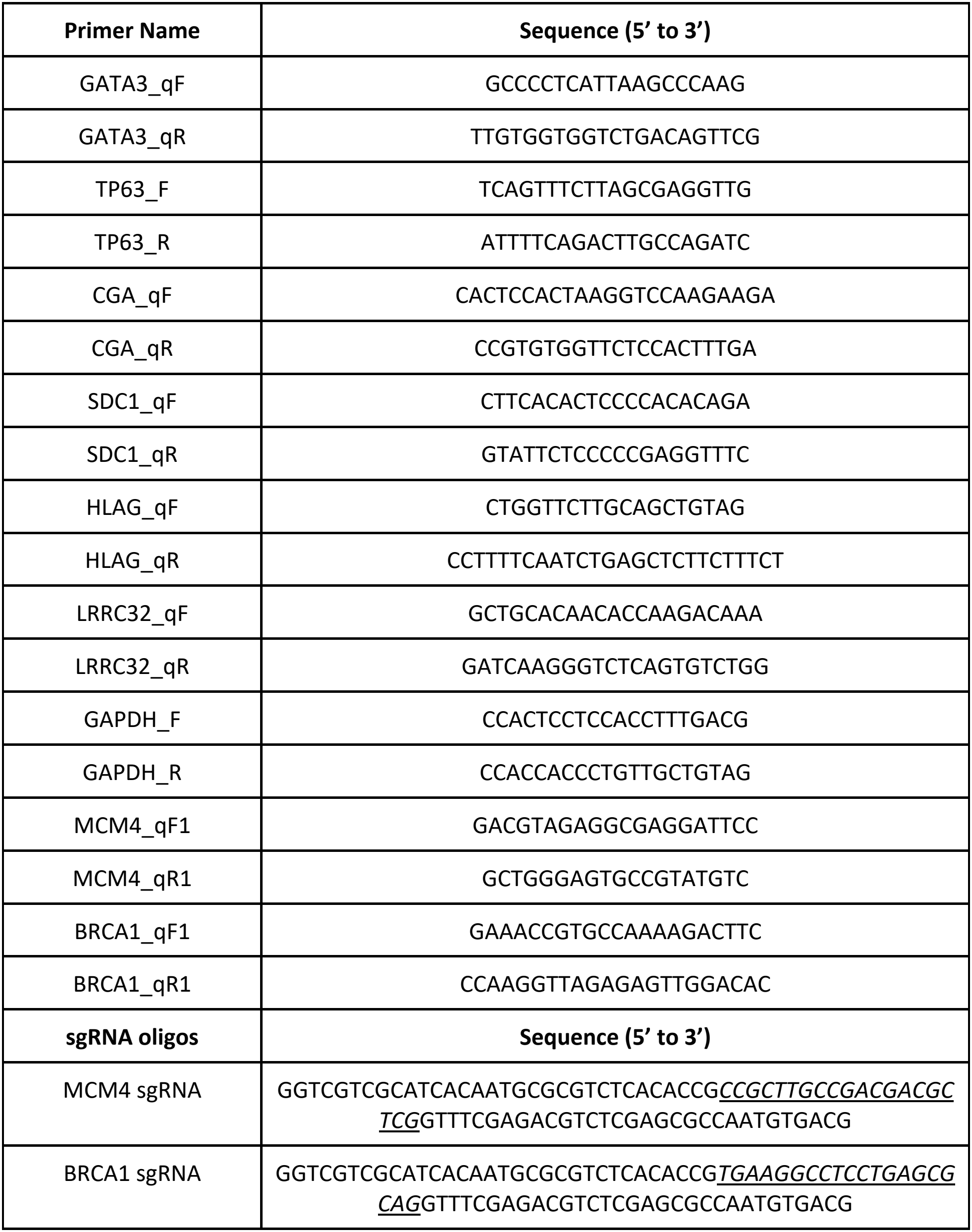
Primer and sgRNA sequences.

**Supplementary Table 2.**
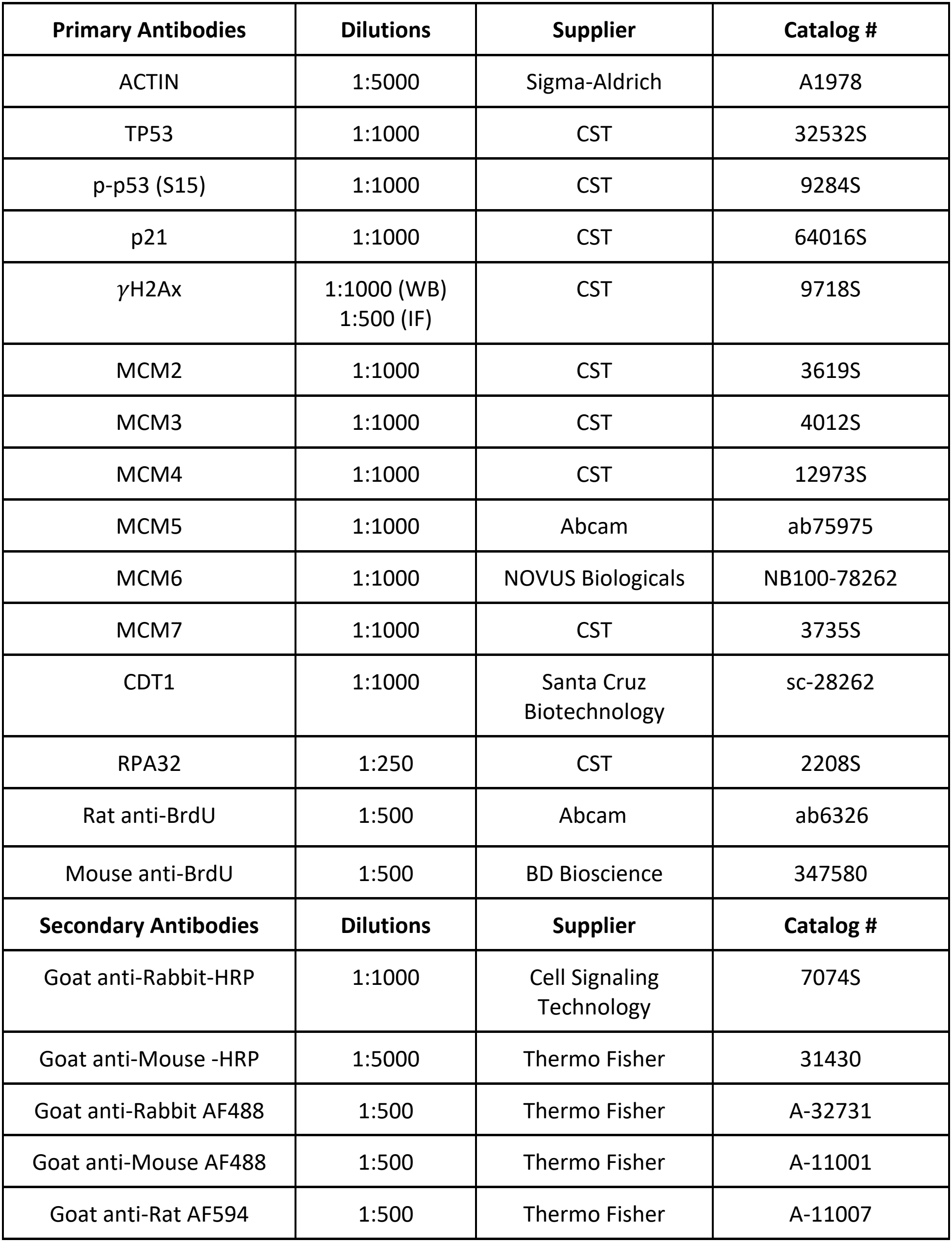
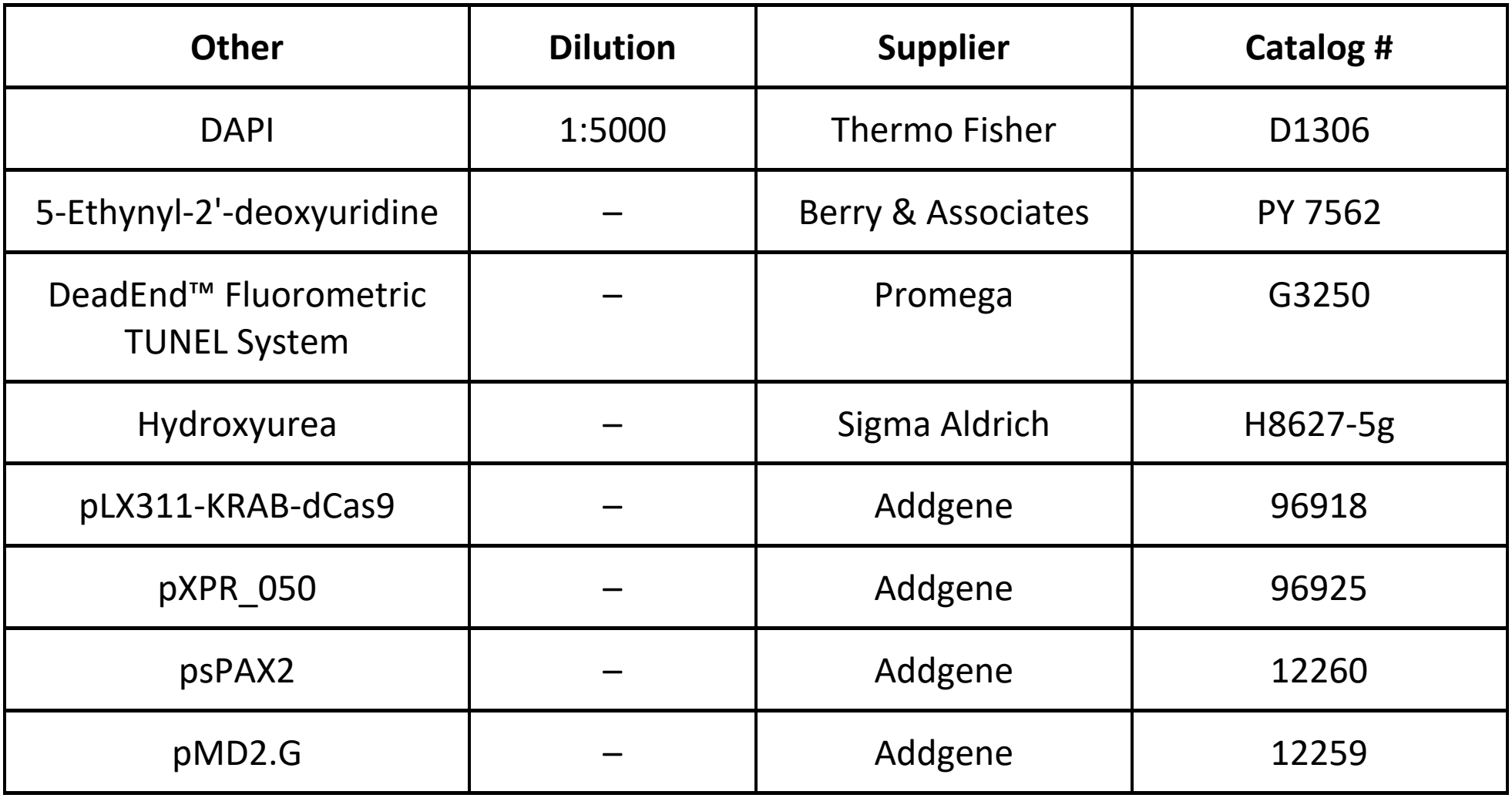
Antibodies and other reagents.

