## Supplementary files for "Human embryonic and trophoblast stem cells possess distinct DNA replication stress responses"

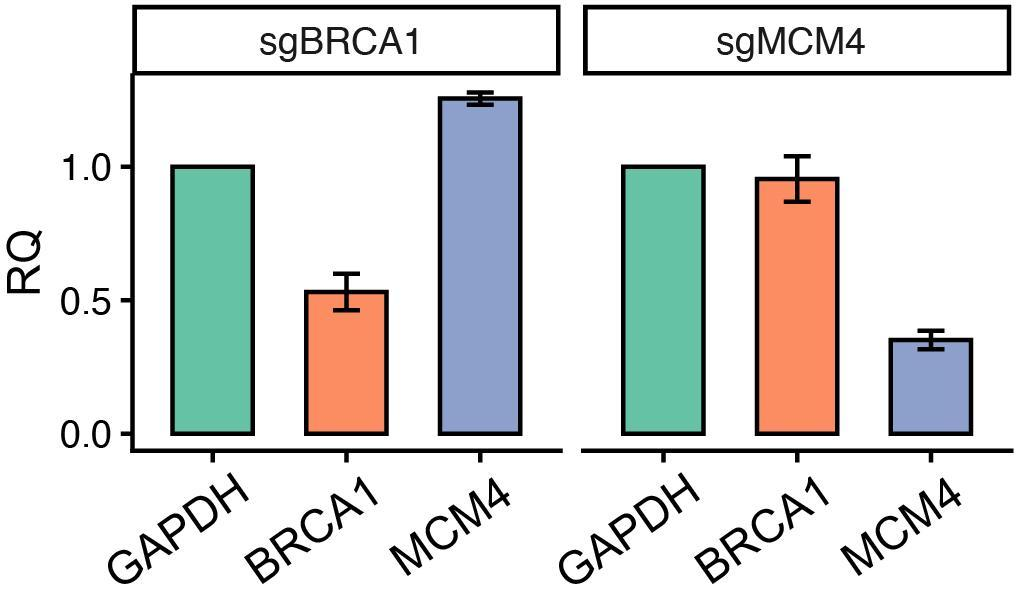

**Supplementary Fig. 1** Expression of *MCM4* and *BRCA1* in TSCs^dCas9-KRAB^ cells transduced with MCM4 or BRCA1 sgRNA.

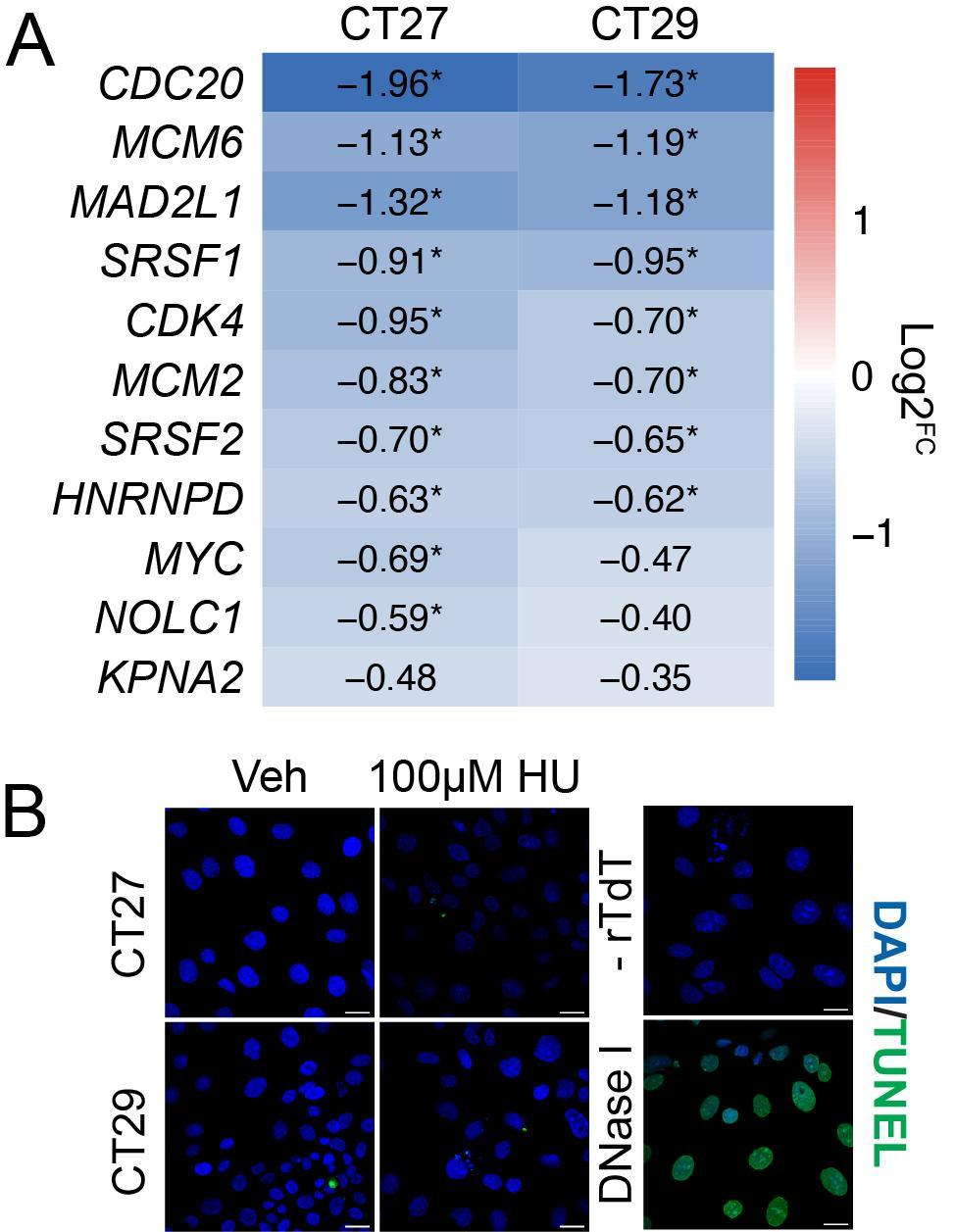

**Supplementary Fig. 2** (A) Log₂ fold changes in the top 10 leading-edge genes shared among significantly under-represented pathways in HU-treated TSC lines. Asterisks indicate *p-adj* < 0.05. (B) TUNEL assay in TSCs treated with 100 μM HU for 72 h.

**Supplementary Table 1. Primer and sgRNA sequences**

| **Primer Name** | **Sequence (5’ to 3’)** |
| --- | --- |
| GATA3_qF | GCCCCTCATTAAGCCCAAG |
| GATA3_qR | TTGTGGTGGTCTGACAGTTCG |
| TP63_F | TCAGTTTCTTAGCGAGGTTG |
| TP63_R | ATTTTCAGACTTGCCAGATC |
| CGA_qF | CACTCCACTAAGGTCCAAGAAGA |
| CGA_qR | CCGTGTGGTTCTCCACTTTGA |
| SDC1_qF | CTTCACACTCCCCACACAGA |
| SDC1_qR | GTATTCTCCCCCGAGGTTTC |
| HLAG_qF | CTGGTTCTTGCAGCTGTAG |
| HLAG_qR | CCTTTTCAATCTGAGCTCTTCTTTCT |
| LRRC32_qF | GCTGCACAACACCAAGACAAA |
| LRRC32_qR | GATCAAGGGTCTCAGTGTCTGG |
| GAPDH_F | CCACTCCTCCACCTTTGACG |
| GAPDH_R | CCACCACCCTGTTGCTGTAG |
| MCM4_qF1 | GACGTAGAGGCGAGGATTCC |
| MCM4_qR1 | GCTGGGAGTGCCGTATGTC |
| BRCA1_qF1 | GAAACCGTGCCAAAAGACTTC |
| BRCA1_qR1 | CCAAGGTTAGAGAGTTGGACAC |
| **sgRNA oligos** | **Sequence (5’ to 3’)** |
| MCM4 sgRNA | GGTCGTCGCATCACAATGCGCGTCTCACACCG*CCGCTTGCCGACGACGCTCG*GTTTCGAGACGTCTCGAGCGCCAATGTGACG |
| BRCA1 sgRNA | GGTCGTCGCATCACAATGCGCGTCTCACACCG*TGAAGGCCTCCTGAGCGCAG*GTTTCGAGACGTCTCGAGCGCCAATGTGACG |

**Supplementary Table 2. Antibodies and other reagents.**

| **Primary Antibodies** | **Dilutions** | **Supplier** | **Catalog #** |
| --- | --- | --- | --- |
| ACTIN | 1:5000 | Sigma-Aldrich | A1978 |
| TP53 | 1:1000 | CST | 32532S |
| p-p53 (S15) | 1:1000 | CST | 9284S |
| p21 | 1:1000 | CST | 64016S |
| 𝛾H2Ax | 1:1000 (WB)  1:500 (IF) | CST | 9718S |
| MCM2 | 1:1000 | CST | 3619S |
| MCM3 | 1:1000 | CST | 4012S |
| MCM4 | 1:1000 | CST | 12973S |
| MCM5 | 1:1000 | Abcam | ab75975 |
| MCM6 | 1:1000 | NOVUS Biologicals | NB100-78262 |
| MCM7 | 1:1000 | CST | 3735S |
| CDT1 | 1:1000 | Santa Cruz Biotechnology | sc-28262 |
| RPA32 | 1:250 | CST | 2208S |
| Rat anti-BrdU | 1:500 | Abcam | ab6326 |
| Mouse anti-BrdU | 1:500 | BD Bioscience | 347580 |
| **Secondary Antibodies** | **Dilutions** | **Supplier** | **Catalog #** |
| Goat anti-Rabbit-HRP | 1:1000 | Cell Signaling Technology | 7074S |
| Goat anti-Mouse -HRP | 1:5000 | Thermo Fisher | 31430 |
| Goat anti-Rabbit AF488 | 1:500 | Thermo Fisher | A-32731 |
| Goat anti-Mouse AF488 | 1:500 | Thermo Fisher | A-11001 |
| Goat anti-Rat AF594 | 1:500 | Thermo Fisher | A-11007 |
| **Other** | **Dilution** | **Supplier** | **Catalog #** |
| DAPI | 1:5000 | Thermo Fisher | D1306 |
| 5-Ethynyl-2'-deoxyuridine | – | Berry & Associates | PY 7562 |
| DeadEnd™ Fluorometric TUNEL System | – | Promega | G3250 |
| Hydroxyurea | – | Sigma Aldrich | H8627-5g |
| pLX311-KRAB-dCas9 | – | Addgene | 96918 |
| pXPR_050 | – | Addgene | 96925 |
| psPAX2 | – | Addgene | 12260 |
| pMD2.G | – | Addgene | 12259 |
